# Region- and layer-dependent emergence of SLIT1 mRNA expression in the prenatal macaque neocortex

**DOI:** 10.64898/2026.12.06.771556

**Authors:** Tetsuya Sasaki, Tetsuo Yamamori

## Abstract

SLIT-ROBO signaling regulates axon guidance and other processes involved in nervous system development, but the prenatal organization of *SLIT1* expression in the primate neocortex remains poorly understood. We examined *SLIT1* mRNA expression by in situ hybridization in five fetal macaques spanning embryonic day (E) 83 to E151 to define its spatiotemporal developmental pattern. At E83, *SLIT1* mRNA was prominent in the deep cortical plate of presumptive primary visual cortex (V1) but weak in more anterior cortical regions. From E91 to E151, *SLIT1* expression progressively acquired distinct laminar patterns with different temporal sequences among cortical regions. In the secondary visual cortex (V2), layer VI expression preceded the emergence of layer IV expression. In the frontal cortex, expression in the middle cortical layers preceded prominent layer VI expression. A bilaminar pattern involving layers IV and VI was already evident in the temporal cortex by E110. In contrast, V1 retained a predominantly layer VI-enriched pattern throughout the prenatal stages examined. These findings demonstrate that *SLIT1* expression is dynamically reorganized in a region- and layer-dependent manner during prenatal macaque corticogenesis rather than developing as a uniform cortical pattern. Together with the previously described postnatal remodeling of *SLIT1* expression, the present results define a developmental trajectory linking early prenatal regionalization with the mature area-specific distribution of *SLIT1* in the macaque neocortex.

## 1. Introduction

SLIT proteins are secreted guidance cues that signal through Roundabout (ROBO) receptors and constitute an evolutionarily conserved system involved in neural circuit formation during development (Brose et al., 1999). Beyond their established role in repulsive axon guidance, SLIT-ROBO signaling regulates several developmental processes, including neural progenitor proliferation and neuronal migration (Blockus and Chédotal, 2016; Borrell et al., 2012). In the developing cerebral cortex, SLIT-ROBO signaling also influences axonal trajectories and dendritic growth, indicating that this signaling system contributes to the establishment of cortical neuronal morphology and connectivity (Whitford et al., 2002). Thus, the spatial and temporal regulation of *SLIT* expression may provide insight into molecular processes accompanying cortical development.

Previous studies have identified V1-enriched *OCC1*/*FSTL1*, *HTR1B*, and *HTR2A* and association-area-enriched *RBP4*, *PNMA5*, and *SLIT1* in the macaque neocortex (Yamamori, 2011). In adult macaques, *HTR1B* and *HTR2A* transcripts are concentrated in the geniculorecipient layers IVA and IVC of V1 (Watakabe et al., 2009). In macaques, *SLIT1* mRNA exhibits pronounced regional and laminar regulation during postnatal development. Around birth, *SLIT1* mRNA is broadly expressed across the neocortex, whereas subsequent area- and layer-dependent downregulation results in relatively high expression in the prefrontal association cortex and low expression in primary sensory areas (Sasaki et al., 2010). Distinct regional and laminar distributions of *SLIT* and *ROBO* transcripts are also present in the entorhinal cortex and hippocampus of postnatal macaques, indicating that SLIT-ROBO signaling remains spatially organized across multiple regions of the primate cerebral cortex and related structures (Sasaki et al., 2020). However, the prenatal development of *SLIT1* expression across the macaque neocortex has not been systematically characterized. Molecular differences among presumptive cortical areas can emerge before mature cytoarchitectonic boundaries become apparent in the developing primate cortex (Donoghue and Rakic, 1999a, 1999b). More recent single-cell studies have further demonstrated that cortical areal signatures and laminar gene-expression patterns are highly dynamic during fetal corticogenesis (Bhaduri et al., 2021). Spatial transcriptomic analyses have also identified a sharp molecular boundary between V1 and V2 during mid-gestation and demonstrated a corresponding V1-V2 boundary in fetal macaques at E76 and E93 (Qian et al., 2025). In parallel, regionally restricted molecular programs associated with prefrontal patterning and connectivity have been identified in the fetal human and macaque neocortex (Shibata et al., 2021). These observations emphasize that cortical area and layer identities are molecularly differentiated during prenatal development and raise the question of how *SLIT1* participates in this developmental landscape.

To address this question, we examined *SLIT1* mRNA expression by in situ hybridization (ISH) in macaque fetuses from embryonic day (E) 83 to E151, spanning major stages of cortical areal and laminar differentiation (Coogan and Van Essen, 1996; Donoghue and Rakic, 1999a). We compared the spatial and laminar distributions of *SLIT1* mRNA in frontal, temporal, V2, and V1 regions at successive developmental stages; when mature cytoarchitectonic boundaries were not yet apparent, the putative V1/V2 boundary was identified using *EFNA5* mRNA expression (Donoghue and Rakic, 1999a). We specifically asked whether the postnatal prefrontal-enriched pattern of *SLIT1* expression is preceded by a stable regional pattern or instead emerges from dynamic, area- and layer-dependent changes during prenatal development (Sasaki et al., 2010). This analysis defines the spatiotemporal organization of *SLIT1* expression during prenatal primate corticogenesis and places it within the broader developmental trajectory of cortical *SLIT1* expression.

## 2. Materials and Methods

### 2.1. Animals, ethics, and tissue preparation

Brain tissues from five fetal macaques were used for histological analysis. Four male cynomolgus macaque (*Macaca fascicularis*) fetuses were examined at E83, E110, E135, and E151 (n = 1 at each stage). One Japanese macaque (*Macaca fuscata*) fetus was examined at E91 (n = 1). Embryonic ages were estimated as the number of days after conception. Pregnant females were sedated, and the abdomen was prepared under sterile conditions. Following a midline abdominal incision, the uterus was exteriorized from the abdomen, the chorioallantoic membrane was opened, and the fetus was delivered. Fetuses received ketamine (16 mg/kg body weight, intramuscularly), followed by sodium pentobarbital (Nembutal; 60 mg/kg body weight) administered through the umbilical cord. Perfusion fixation and subsequent processing of the brain tissues were carried out essentially as described previously (Sasaki et al., 2010). Briefly, perfusion with physiological saline containing heparin was followed by ice-cold 4% paraformaldehyde in phosphate buffer. The brains were postfixed in 4% paraformaldehyde, cryoprotected in sucrose solution, frozen, and sectioned at a thickness of 35 μm. All experimental protocols were approved by the Institutional Animal Care and Use Committee of the National Institutes of Natural Sciences, Japan. All animal procedures were conducted in accordance with the Guide for the Care and Use of Laboratory Animals of the U.S. National Institutes of Health. All efforts were made to minimize animal suffering and the number of animals used.

### 2.2. RNA probe preparation and in situ hybridization

Four cDNA fragments corresponding to *SLIT1* were amplified by reverse transcription-polymerase chain reaction (RT-PCR) using the primer sets listed in Table 1 and subcloned into the pBlueScript II vector. The human reference transcript for *SLIT1* was NM_003061. Digoxigenin (DIG)-labeled riboprobes were generated by in vitro transcription. Riboprobe stock concentrations were adjusted to 0.1 μg/μL and stored at −30°C until use. Single-color ISH was performed essentially as described previously, with a modification of the proteinase K treatment for fetal brain tissue (Sasaki et al., 2010). Free-floating sections were treated with 0.5-2.0 μg/mL proteinase K for 30 min at 37°C and subsequently acetylated and hybridized with DIG-labeled riboprobes. Hybridization, RNase A digestion, SSC washing, and detection with an alkaline phosphatase-conjugated anti-DIG antibody were performed essentially as described previously (Sasaki et al., 2010). The four *SLIT1* probes were initially tested separately and produced comparable spatial expression patterns. After this validation, the probes were combined to enhance hybridization signals. Corresponding *SLIT1* sense probes were processed as negative controls and produced no detectable signals above background levels.

**Table 1.**
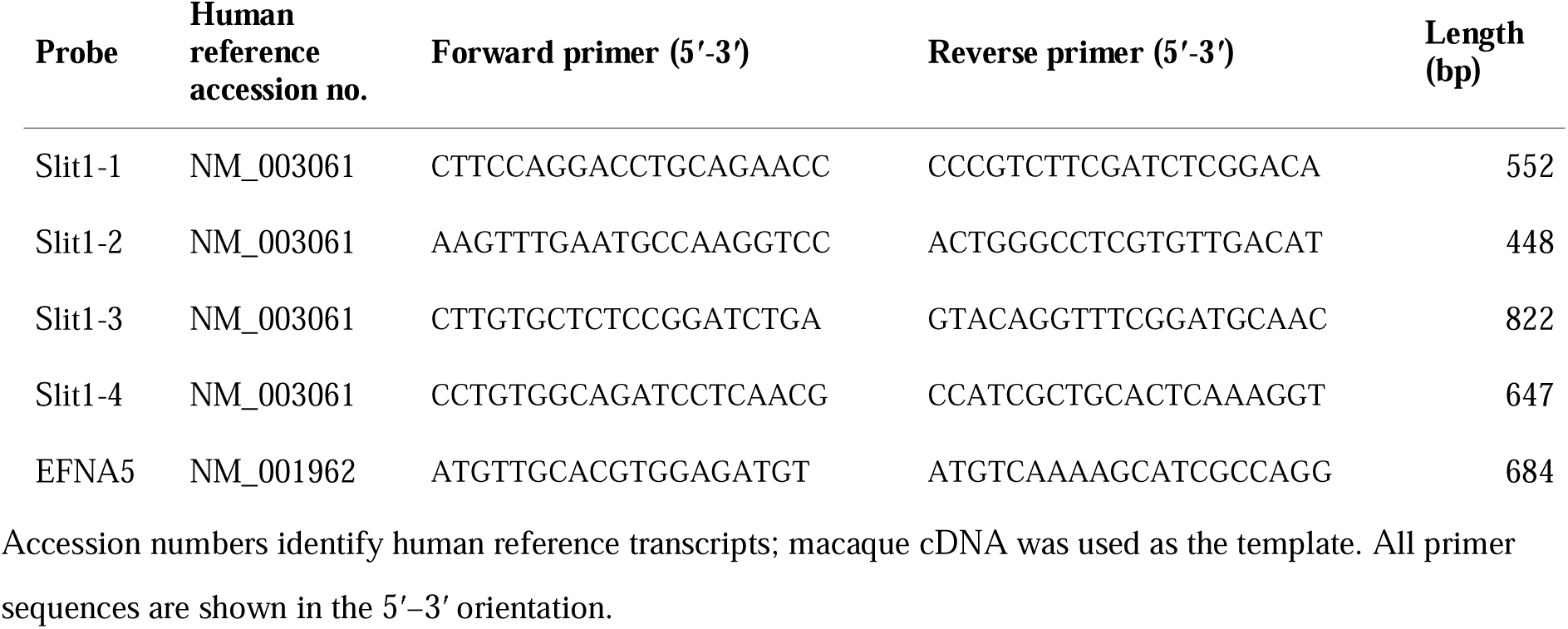
Riboprobes used for *SLIT1* and *EFNA5* in situ hybridization.

An *EFNA5* probe was prepared from a 684-bp fragment amplified from macaque cDNA using the forward and reverse primers listed in Table 1. The human reference transcript for *EFNA5* was NM_001962. Accession numbers in Table 1 identify human reference transcripts rather than deposited macaque probe clones.

### 2.3. Identification of cortical areas and layers

For late prenatal macaques (E110, E135, and E151), cortical areas were identified with reference to a standard rhesus macaque brain atlas and by comparison with adjacent cresyl violet-stained sections (Paxinos et al., 1999). Cortical layers were assigned primarily on the basis of cytoarchitectonic features, including differences in cell density and laminar organization in the adjacent cresyl violet-stained sections.

At earlier developmental stages (E83 and E91), the cytoarchitectonic boundary between V1 and V2 was not yet clearly distinguishable. The putative V1/V2 boundary was therefore identified by ISH for *EFNA5* mRNA using the probe described in Table 1. *EFNA5* expression delineates presumptive visual cortical domains during embryonic primate corticogenesis (Donoghue and Rakic, 1999a).

### 2.4. Image acquisition and processing

Low-magnification images of ISH sections were acquired using a GTX-800 flatbed image scanner (Epson, Tokyo, Japan). Higher-magnification eight-bit grayscale images were obtained using a DP70 digital camera attached to a BX-51 microscope (Olympus, Tokyo, Japan). Background components were subtracted using Image-Pro Plus image-analysis software (Media Cybernetics, Silver Spring, MD, USA). Brightness and contrast were adjusted using Adobe Photoshop CS5 (Adobe Systems, San Jose, CA, USA). Adjustments were applied uniformly to the entire image and were used only for visualization.

## 3. Results

### 3.1. Early prenatal expression of SLIT1 in the visual cortex

At E83, *SLIT1* mRNA showed a distinct regional distribution in the developing neocortex (Fig. 1D; Fig. 2A-C). In the occipital cortical plate, *SLIT1* signals were concentrated in its deepest portion, whereas the signals became progressively weaker toward more anterior cortical regions. Because cytoarchitectonic boundaries between visual cortical areas were not yet clearly discernible at this stage (Fig. 1B), the presumptive V1/V2 boundary was identified using *EFNA5* mRNA expression. *EFNA5* mRNA was broadly distributed within the cortical plate outside presumptive V1 but was restricted to its deepest portion within presumptive V1 (Fig. 1C), allowing the putative V1/V2 boundary to be delineated. Within the regions identified in this manner, *SLIT1* mRNA was weak in the cortical plate of presumptive V2 but was readily detected in the deep portion of the cortical plate in presumptive V1 (Fig. 2B, C). Thus, at E83, *SLIT1* expression was already regionally differentiated within the developing visual cortex.

**Fig. 1.**
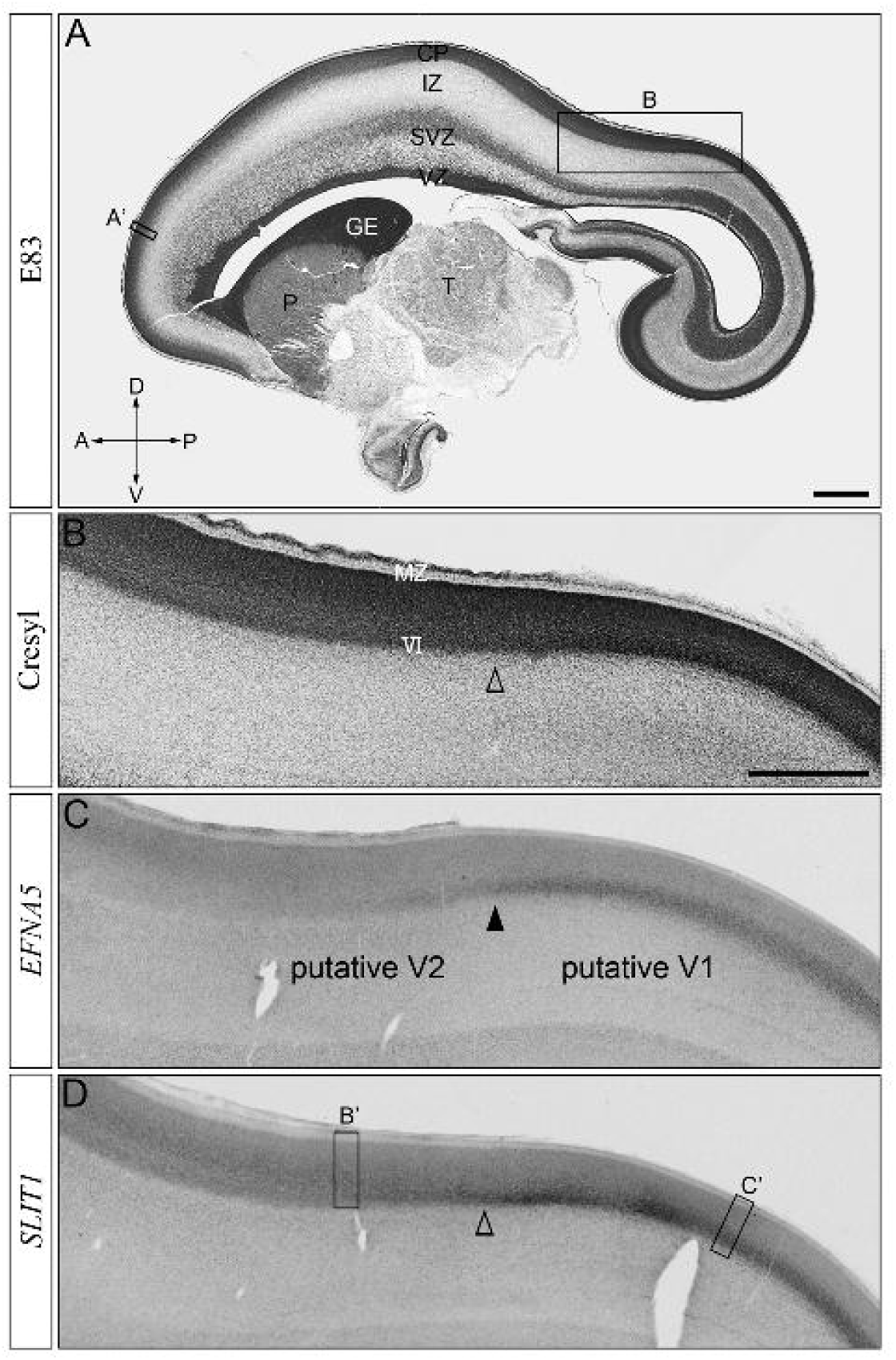
Early expression of *SLIT1* mRNA in the cortical plate of an E83 macaque fetus. (A) Low-magnification sagittal view of an E83 macaque brain. (B-D) Higher-magnification views showing cresyl violet staining (B), *EFNA5* mRNA expression (C), and *SLIT1* mRNA expression (D). The box labeled B in A indicates the region shown in B-D. The putative V1/V2 boundary was identified from the distribution of *EFNA5* mRNA in C and is indicated by arrowheads. *SLIT1* signals were weak in presumptive V2 and prominent in the deep cortical plate of presumptive V1 (D). The small rectangles labeled A′ in A and B′ and C′ in D indicate the regions shown in Fig. 2A-C, respectively. Orientation: A, anterior; P, posterior; D, dorsal; V, ventral. CP, cortical plate; GE, ganglionic eminence; IZ, intermediate zone; MZ, marginal zone; P (anatomical label), putamen; SVZ, subventricular zone; T, thalamus; VZ, ventricular zone; VI, cortical layer VI. Scale bars = 2 mm in A and B.

**Fig. 2.**
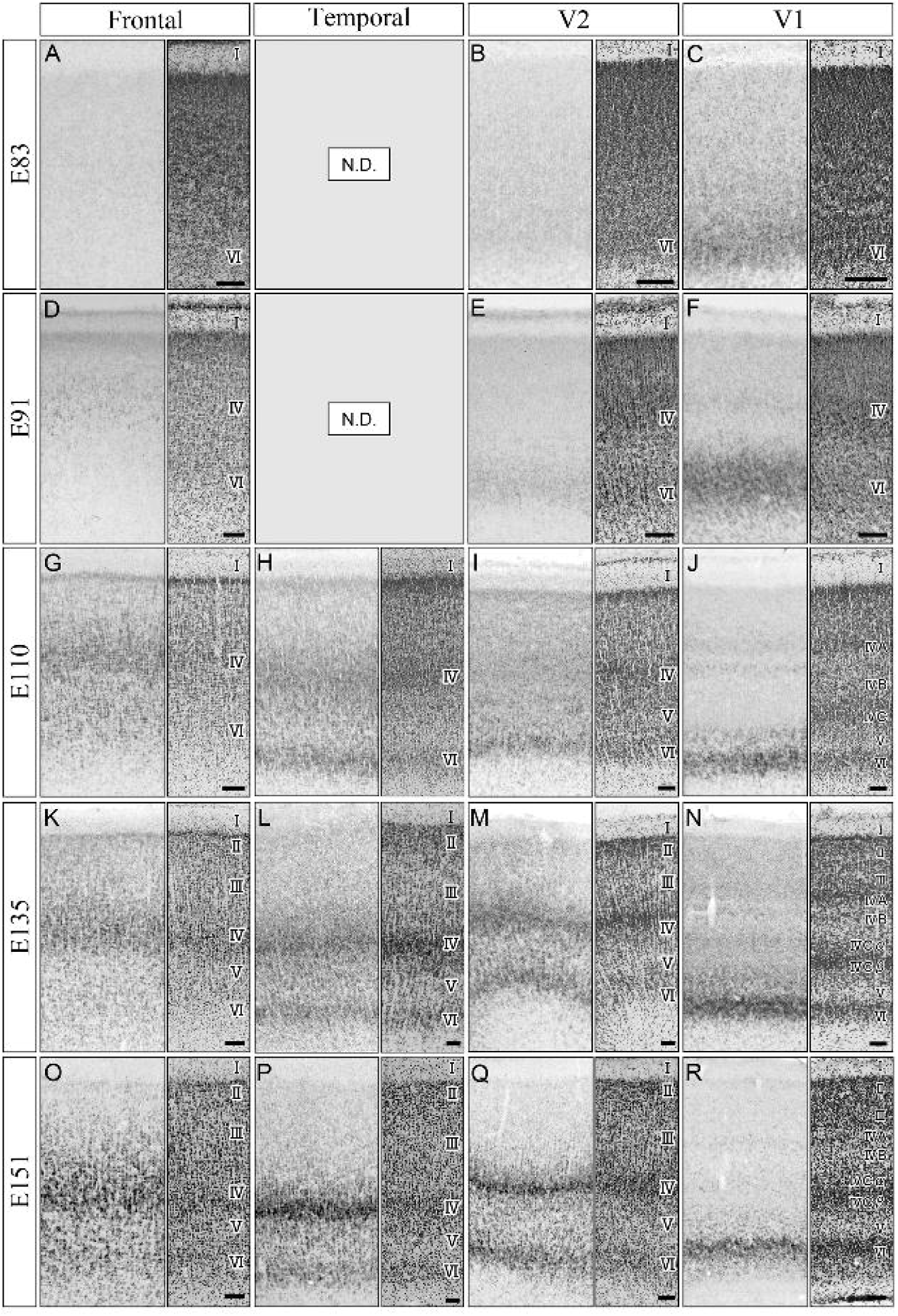
Region-dependent expression of *SLIT1* mRNA in the macaque neocortex during prenatal development. Sagittal sections at E83 (A-C) and coronal sections at E91-E151 (D-R) show *SLIT1* mRNA expression detected by in situ hybridization together with adjacent cresyl violet-stained sections. The E83 images in A-C correspond to the regions indicated in Fig. 1. Developmental stages are as follows: E83 (A-C), E91 (D-F), E110 (G-J), E135 (K-N), and E151 (O-R). Representative regions include the frontal cortex, temporal cortex, V2, and V1, where available. In V2, layer VI expression preceded prominent layer IV expression during prenatal development. In the frontal cortex, expression in the middle cortical layers preceded prominent layer VI expression. A bilaminar distribution involving layers IV and VI was apparent in the temporal cortex by E110. In contrast, V1 retained predominantly deep-layer expression throughout the prenatal stages examined. Frontal, frontal cortex; Temporal, temporal cortex; N.D., no data. Scale bars = 100 µm.

### 3.2. Region-dependent emergence of laminar SLIT1 expression during late prenatal development

From E91 to E151, *SLIT1* mRNA expression changed markedly across cortical layers, and the developmental time course differed among cortical regions (Fig. 2D-R). At E91, the layer VI-enriched expression pattern in V1 was already evident (Fig. 2F), whereas *SLIT1* signals in V2 were weaker (Fig. 2E). In V2, expression was detectable in layer VI at E91 (Fig. 2E) and became more prominent by E110 (Fig. 2I), while expression in layer IV remained weak at these stages. By E135, *SLIT1* signals were prominent in both layers IV and VI (Fig. 2M), establishing a clear bilaminar distribution that was maintained at E151 (Fig. 2Q). A different temporal sequence was observed in the frontal cortex. At E91, weak *SLIT1* expression was detectable in the middle cortical layers (Fig. 2D). This expression became more prominent at E110 and E135 (Fig. 2G, K), whereas signals in the deep layers remained comparatively weak. By E151, layer VI expression had become clearly detectable, resulting in a bilaminar pattern involving layers IV and VI (Fig. 2O). In the temporal cortex, a bilaminar distribution of *SLIT1* mRNA was already apparent at E110 (Fig. 2H) and remained evident at E135 and E151 (Fig. 2L, P). In contrast, V1 retained a predominantly layer VI-enriched pattern at E91, E110, E135, and E151 (Fig. 2F, J, N, R), with little evidence of the prominent layer IV expression observed in the other cortical regions. Thus, *SLIT1* mRNA progressively acquired a layer IV/VI-enriched distribution during late prenatal development, but the sequence of this change differed among cortical regions. Layer VI expression preceded layer IV expression in V2. In the frontal cortex, expression in the middle cortical layers preceded prominent layer VI expression. The bilaminar pattern emerged comparatively early in the temporal cortex.

### 3.3. Developmental trajectory of cortical SLIT1 expression

To place the prenatal changes in *SLIT1* expression within the broader developmental trajectory of the macaque neocortex, we summarized the present prenatal observations together with previously reported postnatal expression patterns (Fig. 3). During prenatal development, *SLIT1* expression changed from an early regionally restricted pattern to a broader, layer-dependent distribution (Fig. 3A-E). At E83, prominent expression was observed in the deep portion of presumptive V1, whereas expression in more anterior cortical regions was weak (Fig. 3A). From E91 to E151, *SLIT1* expression progressively acquired region-dependent laminar distributions outside V1 (Fig. 3B-E). In the frontal cortex, expression in the middle cortical layers preceded prominent layer VI expression. By E151, a prominent bilaminar pattern involving layers IV and VI was evident across several cortical regions, whereas V1 retained relatively strong expression in layer VI and weak expression in layer IV (Fig. 3E).

**Fig. 3.**
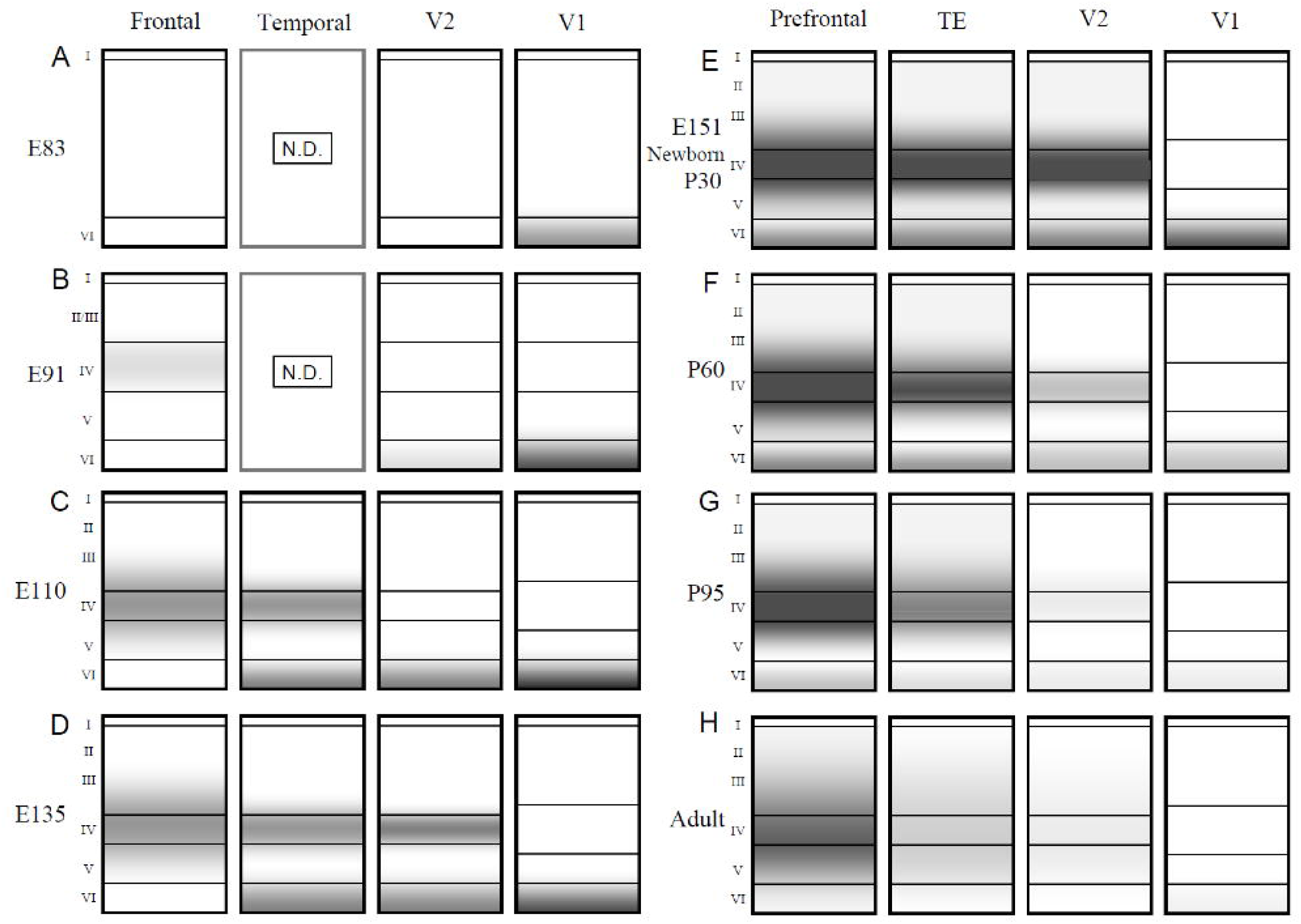
Summary of the developmental trajectory of *SLIT1* mRNA expression in the macaque neocortex. Schematic representation of *SLIT1* mRNA expression patterns in four representative cortical regions-frontal/prefrontal cortex, temporal cortex/TE, V2, and V1-across ten developmental stages represented in eight panels: E83 (A), E91 (B), E110 (C), E135 (D), E151/newborn/P30 (E), P60 (F), P95 (G), and young adulthood (H). Because the overall expression patterns at E151, the newborn stage, and P30 were similar, these stages are summarized together in panel E. Gray shading indicates the approximate relative intensity of *SLIT1* mRNA expression. Panels A-D and the E151 component of panel E are based on the present study. The newborn and P30 patterns summarized in panel E and the postnatal patterns shown in panels F-H are based on previously published observations (Sasaki et al., 2010). During prenatal development, *SLIT1* expression changed from prominent deep cortical plate expression in presumptive V1 at E83 to region-dependent laminar distributions during later fetal stages. By E151, *SLIT1* mRNA was strongly expressed in layers IV and VI in several cortical regions, whereas V1 retained layer VI expression predominantly. During postnatal development, *SLIT1* expression subsequently decreased in an area- and layer-dependent manner. Downregulation occurred earlier in V1 and V2 than in higher-order association areas, ultimately resulting in the prefrontal-enriched expression pattern observed in young adult macaques (Sasaki et al., 2010). The frontal band at E91 (B) represents expression in the middle cortical layers. Cortical layer numbers are indicated at the left of each schematic. Prefrontal, prefrontal cortex; TE, temporal association cortex; N.D., no data.

The late-prenatal pattern was broadly maintained into the early postnatal period, when *SLIT1* mRNA remained widely expressed across the macaque neocortex (Fig. 3E). Subsequently, *SLIT1* expression decreased in an area- and layer-dependent manner (Fig. 3F-H), with downregulation occurring earlier in primary and early sensory areas than in higher-order association areas. By young adulthood, this differential postnatal reduction resulted in relatively high *SLIT1* expression in the prefrontal cortex and low expression in primary sensory areas, particularly V1 (Fig. 3H), as reported previously (Sasaki et al., 2010). Thus, the mature regional pattern of cortical *SLIT1* expression was preceded by a distinct prenatal phase characterized by progressive and region-dependent establishment of laminar expression.

## 4. Discussion

The present study revealed two major features of *SLIT1* expression during prenatal development of the macaque neocortex. First, at E83, *SLIT1* mRNA was already regionally distributed, with prominent expression in the deep portion of presumptive V1 but much weaker expression in more anterior cortical regions. Second, from E91 to E151, *SLIT1* expression progressively acquired distinct laminar patterns in a region-dependent manner: layer VI expression preceded layer IV expression in V2. In the frontal cortex, expression in the middle cortical layers preceded prominent layer VI expression. A bilaminar pattern was already evident in the temporal cortex by E110. In contrast, V1 retained a predominantly layer VI-enriched pattern throughout the prenatal stages examined. These findings indicate that cortical *SLIT1* expression does not develop as a uniform or stable areal pattern but instead undergoes dynamic, region- and layer-dependent reorganization during prenatal corticogenesis. This prenatal phase precedes the area- and layer-specific postnatal downregulation that ultimately produces the prefrontal-enriched expression pattern observed in the mature macaque cortex (Sasaki et al., 2010). Other area-selective genes show different postnatal trajectories: *OCC1* was already preferentially expressed in V1 at birth but subsequently changed its laminar distribution (Tochitani et al., 2003), whereas *RBP4* showed less pronounced area selectivity in neonatal than adult macaques (Komatsu et al., 2005).

The early enrichment of *SLIT1* mRNA in the deep cortical plate of presumptive V1 may be related to the relatively advanced differentiation of infragranular neurons in the developing visual cortex. In fetal rhesus monkeys, pyramidal neurons in prospective infragranular layers undergo substantial differentiation while corticofugal projections from visual cortex are established during this prenatal period (Shatz and Rakic, 1981). Thalamic projections serving the visual system also develop during this period, indicating that E83 falls within an active phase of visual circuit formation (Rakic, 1976). The early molecular distinction observed here is also consistent with recent spatial transcriptomic evidence demonstrating a sharp V1-V2 molecular boundary in fetal primates, including macaques at E76 and E93 (Qian et al., 2025). V1-selective *SEMA7A* expression has also been reported in E83 macaques, providing another molecular example of prenatal areal differentiation (Komatsu et al., 2013). SLIT1 is relevant to these developmental processes because Slit-Robo signaling can repel developing cortical axons, and experimental manipulation of SLIT1 signaling alters dendritic growth and branching in developing cortical neurons (Whitford et al., 2002). Thus, the strong *SLIT1* expression observed in the deep cortical plate of V1 at E83 may accompany the differentiation and connectivity of early-generated infragranular neurons. The subsequent appearance of deep-layer *SLIT1* expression in more anterior cortical regions is consistent with regionally distinct developmental timing; however, the present expression analysis does not establish a causal relationship between *SLIT1* and cortical maturation.

The region-dependent emergence of *SLIT1* expression in layers IV and VI provides a second notable feature of prenatal cortical development. Layer IV and layer VI are closely associated with thalamocortical and corticothalamic circuitry, respectively, and these projection systems undergo substantial organization during prenatal development in macaques. Thalamic projections to the sensorimotor cortex are established by late prenatal stages, indicating that the period examined here encompasses an important phase of maturation of cortical-thalamic connectivity (Darian-Smith et al., 1990). In the developing visual cortex, intrinsic and interareal connections mature in a layer-dependent manner, and substantial remodeling of V1-V2 connectivity continues during prenatal development (Coogan and Van Essen, 1996). In the fetal primate prefrontal cortex, regionally enriched retinoic-acid signaling has been linked to prefrontal patterning, development of granular layer IV, and connectivity with the mediodorsal thalamus, illustrating that distinct molecular programs accompany the development of frontal cortical circuitry (Shibata et al., 2021). Against this developmental background, regional differences in the sequence of *SLIT1* expression suggest that *SLIT1* expression is not determined solely by cortical layer identity. Rather, its temporal regulation may be associated with region-specific programs of neuronal differentiation and circuit formation. Studies of postnatal macaque cortex have also implicated DNA methylation and methyl-binding proteins in area-selective gene expression; notably, MBD4 manipulation affected *RBP4* and *PNMA5* expression but did not markedly alter *SLIT1* expression (Hata et al., 2013). Whether similar epigenetic mechanisms contribute to prenatal *SLIT1* regulation remains unknown.

This interpretation is consistent with recent transcriptomic studies showing that prospective primary sensorimotor and association cortices are shaped by distinct, temporally regulated molecular programs during fetal development (Tsyporin et al., 2026). Notably, axon-guidance genes constitute a prominent component of the molecular programs distinguishing association from primary sensorimotor regions, although *SLIT1* itself was not identified as a direct component of the mechanism tested in that study (Tsyporin et al., 2026). Recent conceptual models of primate prefrontal development likewise propose that axon-guidance-related molecular systems, including ROBO-family signaling components, may contribute to the spatial organization of long-range connectivity and cortical modularity (Yamamori et al., 2026). These studies provide a broader framework in which the regionally regulated prenatal expression of *SLIT1* observed here may be considered, while not establishing a direct mechanistic role for *SLIT1* in prefrontal modularity.

Comparison with rodent studies further suggests that the laminar regulation of *SLIT1* may differ across mammalian species. In the rat brain, developmental expression maps of *Slit* genes did not reveal a prominent layer IV pattern comparable to that observed in the late prenatal macaque neocortex (Marillat et al., 2002). In contrast, the present study showed marked *SLIT1* expression in layer IV of several macaque cortical regions during late prenatal development, followed by substantial postnatal attenuation of this expression as the mature prefrontal-enriched pattern emerged (Sasaki et al., 2010). Recent spatial analyses further indicate that primate cortical areas and layers can acquire molecular identities before mature cytoarchitectonic organization is evident, and that V1-V2 specification can display especially sharp molecular segregation (Bhaduri et al., 2021; Qian et al., 2025). However, because rodent and macaque *SLIT1* expression patterns have not been compared directly under matched experimental conditions and developmental stages, the present findings should be interpreted as evidence of a species-associated difference rather than proof of a primate-specific mechanism. Comparative analyses across species will be required to determine whether transient layer IV expression of *SLIT1* represents a distinctive feature of primate cortical development.

Several limitations should be considered when interpreting the present findings. The number of fetal macaque specimens available at individual developmental stages was limited, and two macaque species were included, restricting assessment of interindividual and species-related variability. The available sampling also did not permit an assessment of sex-related differences in expression. In addition, the present analysis was based on *SLIT1* mRNA detected by ISH and did not directly examine *SLIT1* protein distribution or SLIT-ROBO signaling activity. Functional manipulation of SLIT-ROBO signaling, together with analyses of developing cortical connectivity, will therefore be required to determine whether the observed spatiotemporal changes in *SLIT1* expression contribute causally to cortical circuit development. Direct comparisons among mammalian species using matched developmental stages and experimental conditions will also be important for determining whether the transient layer IV expression observed here represents a distinctive feature of primate corticogenesis. Despite these limitations, the present study defines a prenatal developmental trajectory in which *SLIT1* expression changes from an early deep cortical plate pattern, prominent in presumptive V1, to region-dependent laminar patterns during late prenatal development. Together with the previously described postnatal remodeling of *SLIT1* expression, these findings provide a developmental framework for understanding how the characteristic area- and layer-dependent expression of *SLIT1* emerges in the macaque neocortex (Sasaki et al., 2010).

## 5. Conclusion

*SLIT1* mRNA underwent marked region- and layer-dependent changes during prenatal development of the macaque neocortex. At E83, expression was prominent in the deep cortical plate of presumptive V1 but weak in more anterior cortical regions. From E91 to E151, distinct laminar patterns emerged with different temporal sequences across cortical regions: layer VI expression preceded layer IV expression in V2. In the frontal cortex, expression in the middle cortical layers preceded prominent layer VI expression. A bilaminar pattern was established relatively early in the temporal cortex. In contrast, V1 retained a predominantly layer VI-enriched pattern. These prenatal changes represent an early phase of the developmental trajectory that precedes the postnatal remodeling of *SLIT1* expression and the establishment of its mature area-specific distribution. Although further analyses at the protein and functional levels are required, the present study defines the spatiotemporal organization of *SLIT1* expression during prenatal primate corticogenesis and provides a basis for understanding its developmental regulation in the macaque neocortex.

## Abbreviations

A, anterior; CP, cortical plate; D, dorsal; DIG, digoxigenin; E, embryonic day; EFNA5, ephrin-A5; GE, ganglionic eminence; ISH, in situ hybridization; IZ, intermediate zone; MZ, marginal zone; N.D., no data; P, posterior; Pu, putamen; SVZ, subventricular zone; T, thalamus; TE, temporal association cortex; V, ventral; VZ, ventricular zone.

## Declarations

### CRediT authorship contribution statement

Tetsuya Sasaki: Conceptualization, Investigation, Methodology, Formal analysis, Visualization, Funding acquisition, Writing – original draft, Writing – review & editing. Tetsuo Yamamori: Conceptualization, Supervision, Funding acquisition, Writing – original draft, Writing – review & editing.

### Ethics statement

All experimental protocols were approved by the Institutional Animal Care and Use Committee of the National Institutes of Natural Sciences, Japan. All animal procedures were conducted in accordance with the Guide for the Care and Use of Laboratory Animals of the U.S. National Institutes of Health. All efforts were made to minimize animal suffering and the number of animals used.

### Data availability

The data supporting the findings of this study are retained in archival form and are available from the corresponding author upon reasonable request.

### Declaration of generative AI and AI-assisted technologies in the manuscript preparation process

During the preparation of this work, the authors used ChatGPT (OpenAI) to assist with literature searches, language editing, and reference formatting. After using this tool, the authors reviewed and edited the content as needed and take full responsibility for the content of the published article.

## Supporting information

Declaration_of_competing_interests

## Acknowledgements

We thank Kaoru Sawada and Sonoko Ohsawa of the National Institute for Basic Biology (NIBB) for technical assistance. We also thank Fumiko Ono of the Corporation for Production and Research of Laboratory Primates, and Keiji Terao and Yuko Katakai of the Tsukuba Primate Research Center, National Institute of Infectious Diseases, for providing macaque tissues. We acknowledge the Spectrography and Bioimaging Facility and the Core Research Facilities of NIBB for technical support.

## References

Bhaduri, A., Sandoval-Espinosa, C., Otero-Garcia, M., Oh, I., Yin, R., Eze, U.C., Nowakowski, T.J., Kriegstein, A.R., 2021. An atlas of cortical arealization identifies dynamic molecular signatures. Nature 598, 200–204. 10.1038/s41586-021-03910-8.

Blockus, H., Chédotal, A., 2016. Slit-Robo signaling. Development 143, 3037–3044. 10.1242/dev.132829.

Borrell, V., Cárdenas, A., Ciceri, G., Galcerán, J., Flames, N., Pla, R., Nóbrega-Pereira, S., García-Frigola, C., Peregrín, S., Zhao, Z., Ma, L., Tessier-Lavigne, M., Marín, O., 2012. Slit/Robo signaling modulates the proliferation of central nervous system progenitors. Neuron 76, 338–352. 10.1016/j.neuron.2012.08.003.

Brose, K., Bland, K.S., Wang, K.H., Arnott, D., Henzel, W., Goodman, C.S., Tessier-Lavigne, M., Kidd, T., 1999. Slit proteins bind Robo receptors and have an evolutionarily conserved role in repulsive axon guidance. Cell 96, 795–806. 10.1016/S0092-8674(00)80590-5.

Coogan, T.A., Van Essen, D.C., 1996. Development of connections within and between areas V1 and V2 of macaque monkeys. J. Comp. Neurol. 372, 327–342. 10.1002/(SICI)1096-9861(19960826)372:3<327::AID-CNE1>3.0.CO;2-4.

Darian-Smith, C., Darian-Smith, I., Cheema, S.S., 1990. Thalamic projections to sensorimotor cortex in the newborn macaque. J. Comp. Neurol. 299, 47–63. 10.1002/cne.902990104.

Donoghue, M.J., Rakic, P., 1999a. Molecular evidence for the early specification of presumptive functional domains in the embryonic primate cerebral cortex. J. Neurosci. 19, 5967–5979. 10.1523/JNEUROSCI.19-14-05967.1999.

Donoghue, M.J., Rakic, P., 1999b. Molecular gradients and compartments in the embryonic primate cerebral cortex. Cereb. Cortex 9, 586–600. 10.1093/cercor/9.6.586.

Hata, K., Mizukami, H., Sadakane, O., Watakabe, A., Ohtsuka, M., Takaji, M., Kinoshita, M., Isa, T., Ozawa, K., Yamamori, T., 2013. DNA methylation and methyl-binding proteins control differential gene expression in distinct cortical areas of macaque monkey. J. Neurosci. 33, 19704–19714. 10.1523/JNEUROSCI.2355-13.2013.

Komatsu, Y., Watakabe, A., Hashikawa, T., Tochitani, S., Yamamori, T., 2005. Retinol-binding protein gene is highly expressed in higher-order association areas of the primate neocortex. Cereb. Cortex 15, 96–108. 10.1093/cercor/bhh112.

Komatsu, Y., Toita, S., Ohtsuka, M., Takahata, T., Tochitani, S., Yamamori, T., 2013. Genes selectively expressed in the visual cortex of the Old World monkey, in: Kageyama, R., Yamamori, T. (Eds.), Cortical Development: Neural Diversity and Neocortical Organization. Springer, Tokyo, pp. 263–276. 10.1007/978-4-431-54496-8_13.

Marillat, V., Cases, O., Nguyen-Ba-Charvet, K.T., Tessier-Lavigne, M., Sotelo, C., Chédotal, A., 2002. Spatiotemporal expression patterns of slit and robo genes in the rat brain. J. Comp. Neurol. 442, 130–155. 10.1002/cne.10068.

Paxinos, G., Huang, X., Toga, A.W., 1999. The Rhesus Monkey Brain in Stereotaxic Coordinates. Academic Press, San Diego.

Qian, X., Coleman, K., Jiang, S., Kriz, A.J., Marciano, J.H., Luo, C., Cai, C., Manam, M.D., Caglayan, E., Lai, A., Exposito-Alonso, D., Otani, A., Ghosh, U., Shao, D.D., Andersen, R.E., Neil, J.E., Johnson, R., LeFevre, A., Hecht, J.L., Micali, N., Sestan, N., Rakic, P., Miller, M.B., Sun, L., Stringer, C., Li, M., Walsh, C.A., 2025. Spatial transcriptomics reveals human cortical layer and area specification. Nature 644, 153–163. 10.1038/s41586-025-09010-1.

Rakic, P., 1976. Prenatal genesis of connections subserving ocular dominance in the rhesus monkey. Nature 261, 467–471. 10.1038/261467a0.

Sasaki, T., Komatsu, Y., Watakabe, A., Sawada, K., Yamamori, T., 2010. Prefrontal-enriched SLIT1 expression in Old World monkey cortex established during the postnatal development. Cereb. Cortex 20, 2496–2510. 10.1093/cercor/bhp319.

Sasaki, T., Komatsu, Y., Yamamori, T., 2020. Expression patterns of SLIT/ROBO mRNAs reveal a characteristic feature in the entorhinal-hippocampal area of macaque monkeys. BMC Res. Notes 13, 262. 10.1186/s13104-020-05100-7.

Shatz, C.J., Rakic, P., 1981. The genesis of efferent connections from the visual cortex of the fetal rhesus monkey. J. Comp. Neurol. 196, 287–307. 10.1002/cne.901960208.

Shibata, M., Pattabiraman, K., Lorente-Galdos, B., Andrijevic, D., Kim, S.-K., Kaur, N., Muchnik, S.K., Xing, X., Santpere, G., Sousa, A.M.M., Sestan, N., 2021. Regulation of prefrontal patterning and connectivity by retinoic acid. Nature 598, 483–488. 10.1038/s41586-021-03953-x.

Tochitani, S., Hashikawa, T., Yamamori, T., 2003. Expression of occ1 mRNA in the visual cortex during postnatal development in macaques. Neurosci. Lett. 337, 114–116. 10.1016/S0304-3940(02)01311-3.

Tsyporin, J., Zhang, M., Qi, C., Segal, A., Li, X., Kim, H., Choi, S.-H., Pavlovic, I., Bandiera, S., Finn, T., Kim, S.-K., Shibata, A., Nakamura, T., Onishi, K., Zhang, Z., Hammarlund, E., Su, G., Salla, N., Kachko, J., Hawley, C., Li, S., Doyle, D.Z., Peng, X., Nottoli, T., Ruiz-Reig, N., Tissir, F., Nakagawa, Y., Herzog, E., Ma, S., Gobeske, K., Pattabiraman, K., Shimogori, T., Duque, A., Fornito, A., Huang, H., Shibata, M., Chen, B., Sestan, N., 2026. Competing programs shape cortical sensorimotor-association axis development. Nature 656, 688–699. 10.1038/s41586-026-10699-x.

Watakabe, A., Komatsu, Y., Sadakane, O., Shimegi, S., Takahata, T., Higo, N., Tochitani, S., Hashikawa, T., Naito, T., Osaki, H., Sakamoto, H., Okamoto, M., Ishikawa, A., Hara, S., Akasaki, T., Sato, H., Yamamori, T., 2009. Enriched expression of serotonin 1B and 2A receptor genes in macaque visual cortex and their bidirectional modulatory effects on neuronal responses. Cereb. Cortex 19, 1915–1928. 10.1093/cercor/bhn219.

Whitford, K.L., Marillat, V., Stein, E., Goodman, C.S., Tessier-Lavigne, M., Chédotal, A., Ghosh, A., 2002. Regulation of cortical dendrite development by Slit-Robo interactions. Neuron 33, 47–61. 10.1016/S0896-6273(01)00566-9.

Yamamori, T., 2011. Selective gene expression in regions of primate neocortex: implications for cortical specialization. Prog. Neurobiol. 94, 201–222. 10.1016/j.pneurobio.2011.04.008.

Yamamori, T., Watakabe, A., Skibbe, H., 2026. Intrinsic elaboration of prefrontal modularity: a dual-control model of axon bundling and synaptic docking. Front. Neuroanat. 20, 1761080. 10.3389/fnana.2026.1761080.

