## Supplementary material for "Region- and layer-dependent emergence of SLIT1 mRNA expression in the prenatal macaque neocortex": Declaration_of_competing_interests

**Journal:** Gene Expression Patterns

*Draft for author confirmation*

The authors declare no known competing financial interests or personal relationships that could have appeared to influence the work reported in this paper.
